# HOMEOSTATIC REGULATION OF NATURAL ANTIBODY TITERS BY REGULATORY T CELLS

**DOI:** 10.64898/2026.12.08.770554

**Authors:** Madison Collins, Daniela Mittermueller, Sreenivasulu Gunti, Lara Myers, Luigi Notarangelo, Ottavia M. Delmonte, Ulf Dittmer, Kim J. Hasenkrug

## Abstract

Natural antibodies are polyreactive immunoglobulins present from birth and form a primary defense against pathogens as part of the innate immune system. Natural antibodies are also involved in the control of inflammatory and autoimmune responses. Since natural antibodies can display autoreactivity, maintenance of normal homeostatic titers is regulated, but the mechanism of this regulation is poorly understood. In the current study we show that mice either depleted of regulatory T cells (Tregs) or with genetic defects in Tregs (scurfy mice) had significantly higher natural antibody titers than controls. Furthermore, two of nine human patients with clinical diseases associated with Treg dysfunction also showed extremely high titers of natural antibodies. These results indicate that Tregs play a critical role in the regulation of natural antibody titers in mice and possibly in humans as well.

## Introduction

All jawed vertebrates contain a subset of B cells that produce “natural” antibodies [1,2]. Natural antibodies react with low affinity to foreign antigens to which the host has never been exposed, and may also have low affinity self-reactivity [3–6]. Newborn animals produce natural antibodies, largely comprised of polyreactive antibodies, which are germline or near-germline-encoded IgM, IgG or IgA immunoglobulins with relatively flexible antigen-binding pockets [5] and high cross reactivity with unrelated antigens [3,7,8]. Natural antibodies play an important role in innate immunity. Although they do not undergo affinity maturation like adaptive antibodies, they display avid binding to a variety of bacteria and viruses, can activate the complement pathway, and can enhance FC-mediated phagocytosis to provide innate defense against infection [9]. Interestingly, natural antibodies also play a vital role in maintaining the homeostatic state of the immune system including the prevention of pathological inflammation and autoimmunity [10–12].

Many polyreactive antibodies in normal healthy animals are also autoreactive, and counterintuitively, these antibodies appear to serve a protective role in preventing autoimmune disease and inflammatory disorders [12,13]. As examples, antibodies against inflammatory cytokines appear to prevent inflammatory tissue damage [14], and autoreactive natural antibodies may shield self-antigens from adaptive B cells to prevent the development of high affinity, pathogenic antibodies [10,12,15]. In addition, natural antibodies bind to autoantigens found on and/or released from apoptotic cells to facilitate phagocytosis and removal [10]. The clearance of cellular debris may decrease exposure of the adaptive immune system to intracellular antigens and mitigate the development of autoimmune diseases [16]. On the other hand, dysregulated autoreactive antibodies can also contribute to inflammatory diseases [17], and it has been found that systemic lupus erythematosus (SLE) patients have significantly more polyreactive IgM and IgG than healthy controls [18]. Thus, regulatory control over the levels of polyreactive antibodies is likely important in preventing detrimental effects, but little is known about how natural antibody titers are regulated. It has been shown that CD4^+^ regulatory T cells (Tregs) control adaptive antibody responses [19], but Treg-mediated control of natural antibodies has not been demonstrated. Tregs are known to be critical for the prevention of autoimmune diseases, and while they are best understood in terms of suppressing T cells, they may also play an important role in controlling autoimmune B cells as in SLE [20,21]. Another indication that Tregs control autoimmune B cell responses is that Scurfy mice, which lack Tregs due to mutations of *Foxp3,* the master regulator of Tregs [22,23], develop an SLE-like autoimmune pathology [24], with high titers of autoantibodies [25]. In humans, patients with Treg dysfunction due to *Foxp3* mutations develop Autoimmune Enteropathy (AIE) and Immunodysregulation Polyendocrinopathy Enteropathy X-linked (IPEX) syndrome. Some of these patients have been described to develop various autoimmune antibodies [26]. However, in none of these studies were associations with polyreactive antibodies investigated.

In this study we investigate whether Tregs play a role in the control of polyreactive antibody responses. We find that mice either experimentally depleted of Tregs or genetically deficient in Tregs have significantly increased titers of polyreactive antibodies. Results from human patients with diseases involving Treg dysfunction were less definitive, but two of the nine patients investigated had very high polyreactive IgM and IgG titers.

## Materials & Methods

### Ethics statement

All animal studies and procedures were approved by the Institutional Animal Care and Use Committee at Rocky Mountain Laboratories, National Institute of Allergy and Infectious Diseases (NIAID), National Institutes of Health (NIH)-approval: 2013-066 or by central animal laboratory (ZTL) of the University Hospital Essen and by the office of nature, environment and consumer protection North-Rhine Westphalia (Germany) (LANUV). Work was carried out in accordance with the institutional and local guidelines for animal use in Germany and the USA and followed the guidelines and basic principles in the United States Public Health Service Policy on Humane Care and Use of Laboratory Animals, the Animal Welfare Act and the Guide for the Care and Use of Laboratory Animals and conformed to the guidelines of the National Institutes of Health (NIH).

### Mice

Experiments were conducted using female B6.129(Cg)-*Foxp3tm3(DTR/GFP)Ayr*/J (B6.FOXP3-DTR-GFP) mice obtained from Jackson Labs (JAX stock #016958) or male and female DEREG mice. DEREG mice were kindly provided by Tim Sparwasser (current affiliation: Institute of Medical Microbiology and Hygiene, University Medical Center of the Johannes Gutenberg-University Mainz, Mainz, Germany) and bred at the University Hospital Essen. All the mice were 8–30 weeks old at the beginning of the experiments. B6.FOXP3-DTR mice [36] express the human diphtheria toxin (DT) receptor and DEREG-mice [27] express a simian DT receptor-enhanced green (DTR-eGFP) fluorescent protein downstream and under transcriptional control of the *foxp3* locus. B6.Cg-Foxp3sf/J (Scurfy) mice were purchased from Jackson Laboratories (Jax stock #:004088) [37]. This strain is deficient in the function of Treg cells due to mutations in the Foxp3 locus.

### Mouse Treatments, Surface and Intracellular Staining Antibodies and Flow Cytometry

For Treg depletion experiments, wt B6 mice or B6.Foxp3DTR or DEREG mice were injected with 0.5 ug of DT by the intraperitoneal (i.p.) route (Merck; 322326-1mg) on days 0, 3, and 6, left untreated (untreated control) or treated with pharmaceutical grade saline (mock-control).

Mice were euthanized on day 7. Spleen cells from DEREG mice were homogenized and analyzed by flow cytometry. Foxp3 positive cells were identified by eGFP that was detected by flow cytometry analysis. The antibodies used for cell staining were from BD Pharmingen, BioLegend or Invitrogen and were: AF700-anti-CD45 (30-F11), BV711-anti-CD3 (17A2), BV605-anti-CD4 (RM4-5), BUV805-anti-CD8 (53-6.7), PE-anti-CD43 (1B11), eF660-Ki67 (SolA15), BV750-anti-CD19 (6D5), BUV496-anti-B220/CD45R (RA3-6B2), FITC-anti-CD86 (GL-1), and PE-anti-IA/IE (M5/114.15.2). Intracellular staining was performed using the eBioscience Foxp3 staining kit from Invitrogen following the recommendations. The flow cytometric data were collected using a SYMPHONY (BD Biosciences) and analyzed using FlowJo (BD Biosciences). Scurfy mice were euthanized immediately after weaning from dams (around 18 days of age). Males were euthanized and heparinized blood was collected for plasma downstream analysis.

### Mouse Genotyping

Mouse genotyping for *foxp3* and *myd88* presence was completed by Transnetyx Genetic Monitoring service.

### ELISA

96 well plates were coated with 100μl of 5μg/ml of 2,4-dinitrophenol-bovine serum albumin (DNP-BSA; BioSearch Technologies, #D-5050-10) in 50 mM bicarbonate coating buffer pH 9.6, overnight at 4°C. Plates were washed three times with PBS + 0.05% Tween-20 (PBS-T) and blocked for 2 hours with PBS+ 1% BSA for 2 hours. Plasma was serially diluted and incubated for 1 hour before washing three times. Samples were either incubated with goat anti-mouse IgM-biotin (Southern biotech #1021-08) at 1:5000 dilution for 1 hour and followed with a 30 minute incubation with streptavidin-HPR (1:1000) or were incubated for an hour goat anti-mouse IgG-Fc-HRP at 1:5000 to respective wells (Southernbiotech 1033-05). ABTS substrate (Life Technologies # 002024) was used to develop signal for 15 minutes before reading at 405nm on a spectrophotometer.

### Statistical Analyses

All statistical analysis were performed using GraphPad Prism 8 (GraphPad Software). Data were evaluated with either unpaired T test, ordinary one-way ANOVA and Tukey’s post-test to correct for multiple comparisons or by two-tailed Mann-Whitney test as indicated in the figure legends.

## Results

To examine the involvement of Tregs in the control of polyreactive antibody titers, we specifically depleted Tregs from adult mice using DEREG mice, which express a diphtheria toxin (DT) receptor – eGFP fusion protein under the control of the *foxp3* locus such that only Tregs express the receptor and are killed upon injection of DT [27,28]. To determine the efficacy of DT-treatments we used flow cytometric analysis of spleen cells at 7 days post-initiation of DT injections every third day. The depletion of Foxp3^+^ Tregs was essentially complete at that time point (Fig. 1A). As expected from previous studies [28,29], loss of Tregs was associated with significantly increased proportions of activated (CD43^+^) CD4^+^ T cells as well as increased proliferation as indicated by intranuclear staining of Ki-67 (Fig. 1B, C). CD8+ T cells were also significantly more activated and proliferative (Fig. 1D, E). There was no indication of B cell activation by increased expression of CD86 (Fig. 1F) or MHC class II molecules (Fig. 1G), but the proportion of Ki-67+ proliferative B cells was significantly increased in the DT-treated mice (Fig. 1H).

**Figure 1.**
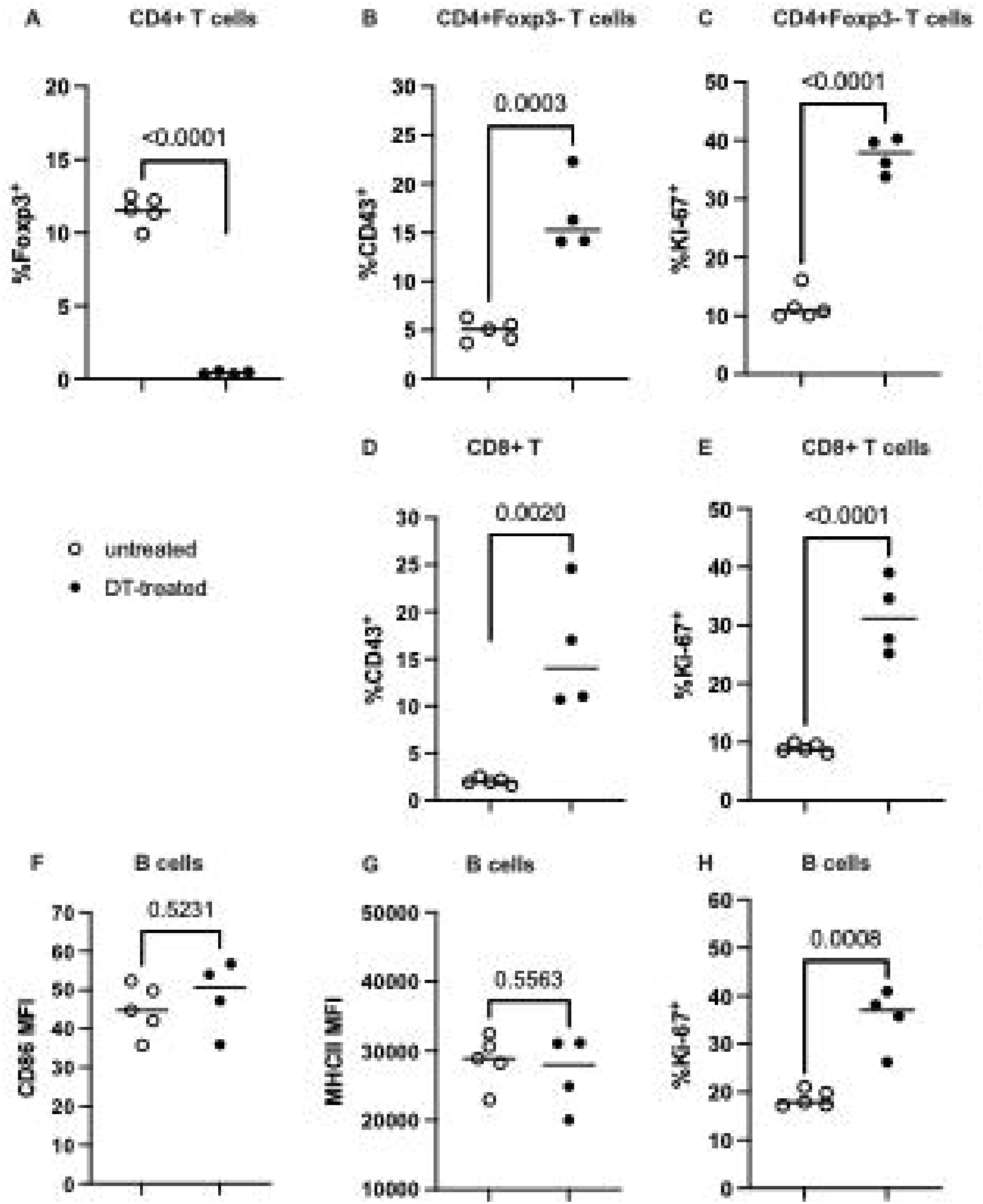
Adult DEREG mice were used in these experiments. DT indicates treatment with diphtheria toxin to eliminate regulatory T cells (filled circles). Frequencies of **A)** FoxP3^+^ Tregs from total CD4+ T cells and the percentage of **B)** CD43^+^ and **C)** Ki-67^+^CD4^+^ Foxp3^-^Thelper cells. Percentage of **D)** CD43^+^ and **E)** Ki-67^+^ CD8^+^ T cells. Surface expression of **F)** CD86 and **G)** MHCII on CD19^+^B220^+^ B cells indicated through MFI. **H)** Frequency of Ki-67^+^ B cells. Control mice (open circles) were left untreated. n = 5 mice for untreated controls and n = 4 mice for the DT-treated group. Statistical analyses were done by unpaired T test and exact P values are shown. The bar indicates the mean.

As a surrogate to measure polyreactive antibody titers, we quantified reactivity against dinitrophenol (DNP), an antigen that is not present in the environment, and to which the host would not have been exposed. Reactivity against DNP is thus considered to be polyreactive and can be used to provide relative measurements of polyreactive antibody titers[18]. At 7 days post-Treg depletion with diphtheria toxin, anti-DNP titers were significantly higher in B6.FoxP3.DTR (DTR) mice compared to mock-treated controls (Fig. 2A), and the titers increased even more by 14 days (Fig. 2B). In contrast, wild type B6 mice that did not express the DT receptor were not affected by DT treatment at either time point (Fig. 2C, D). Natural antibodies also contain autoreactive antibodies, which may or may not be polyreactive. Autoreactive antibody titers were analyzed by measuring reactivity against double stranded DNA (dsDNA), and we found that anti-dsDNA antibody titers also increased significantly following depletion of Tregs (Fig. 2E, F). These results indicated that loss of Tregs resulted in significantly increased titers of natural, polyreactive (anti-DNP) antibodies.

**Figure 2.**
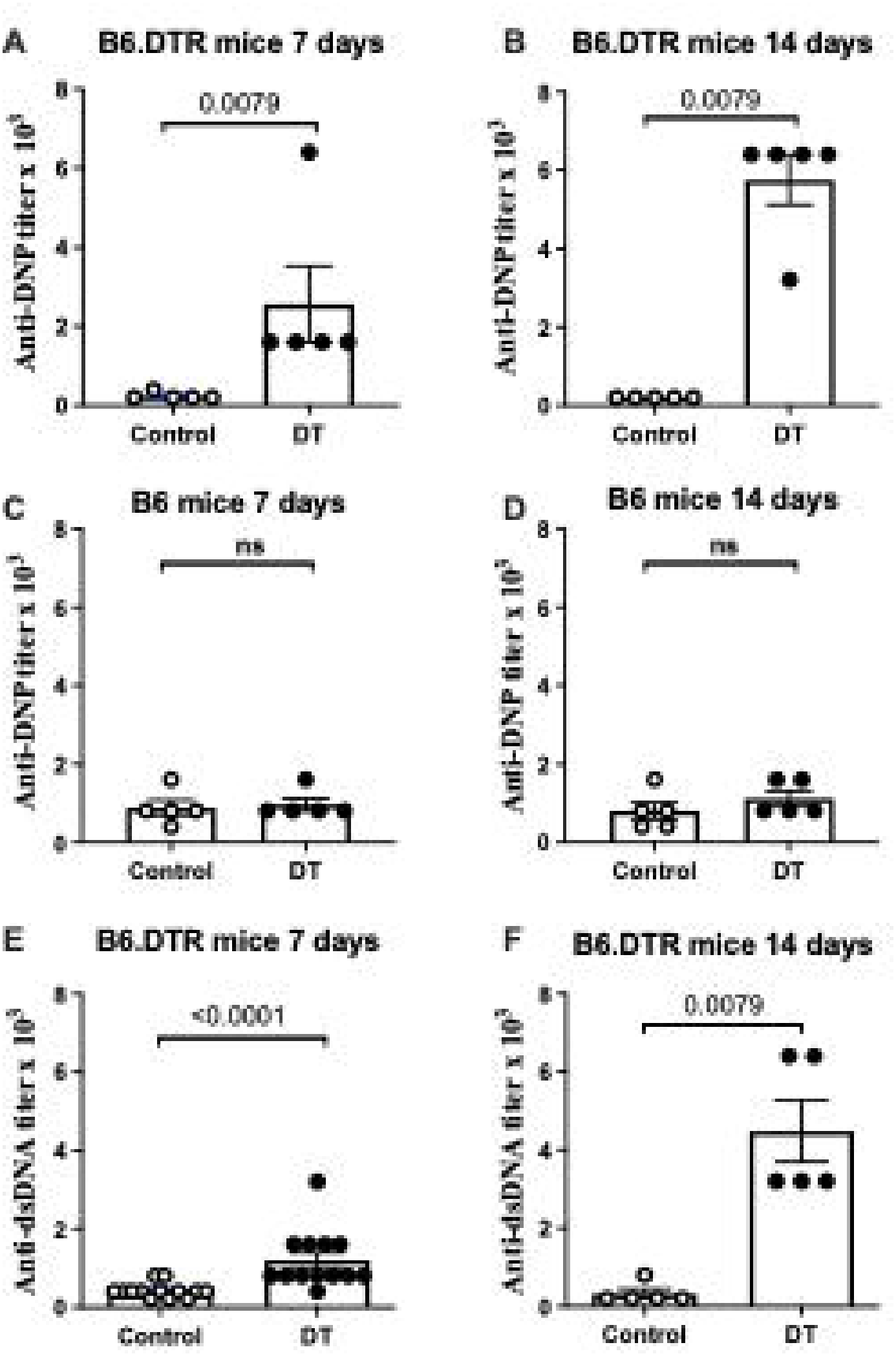
Adult C57BL/6 (B6) and B6.129(Cg)-*Foxp3tm3(DTR/GFP)Ayr*/J (B6.DTR) female mice were used in these experiments. DT indicates treatment with diphtheria toxin to eliminate regulatory T cells (filled circles). Control mice (open circles) were treated with pharmaceutical grade saline. Titers of total Ig are shown. n = 5 mice per group for all panels except E. For E, n = 13 mice per group. Statistical analyses were done by two-tailed Mann-Whitney test and exact P values are shown. Error bars indicate standard deviations.

As a second approach to investigate modulatory control of natural antibodies by Tregs, we studied scurfy mice, which have an X-linked genetic deficiency in Tregs due to a mutated *foxp3* gene [22,24,25,29]. It is known that male mice carrying the scurfy allele suffer from a lymphoproliferative disease due to loss of regulation by Tregs, but effects of the scurfy mutation on natural antibody titers have not been reported. Male mice carrying the scurfy allele generally die between 16 and 25 days of age so the propagation of scurfy mice is carried out using females heterozygous for scurfy bred to wild type males [22,24,25,29]. Thus, half the male offspring carry scurfy while the other half are wild type. Compared to wild type littermates at 18 days of age, scurfy mice had very high titers of polyreactive IgM antibodies (Fig. 3A). Although IgM is the predominant immunoglobulin subclass of natural antibodies, the IgG subclass is also considered important for natural antibody function [11]. In addition to increased polyreactive antibodies of the IgM subclass, we also observed significantly higher titers of polyreactive IgG antibodies in scurfy mice compared to wild type littermates (Fig. 3B). These results confirmed a modulatory role for Tregs in maintaining homeostatic levels of natural antibodies in mice.

**Figure 3.**
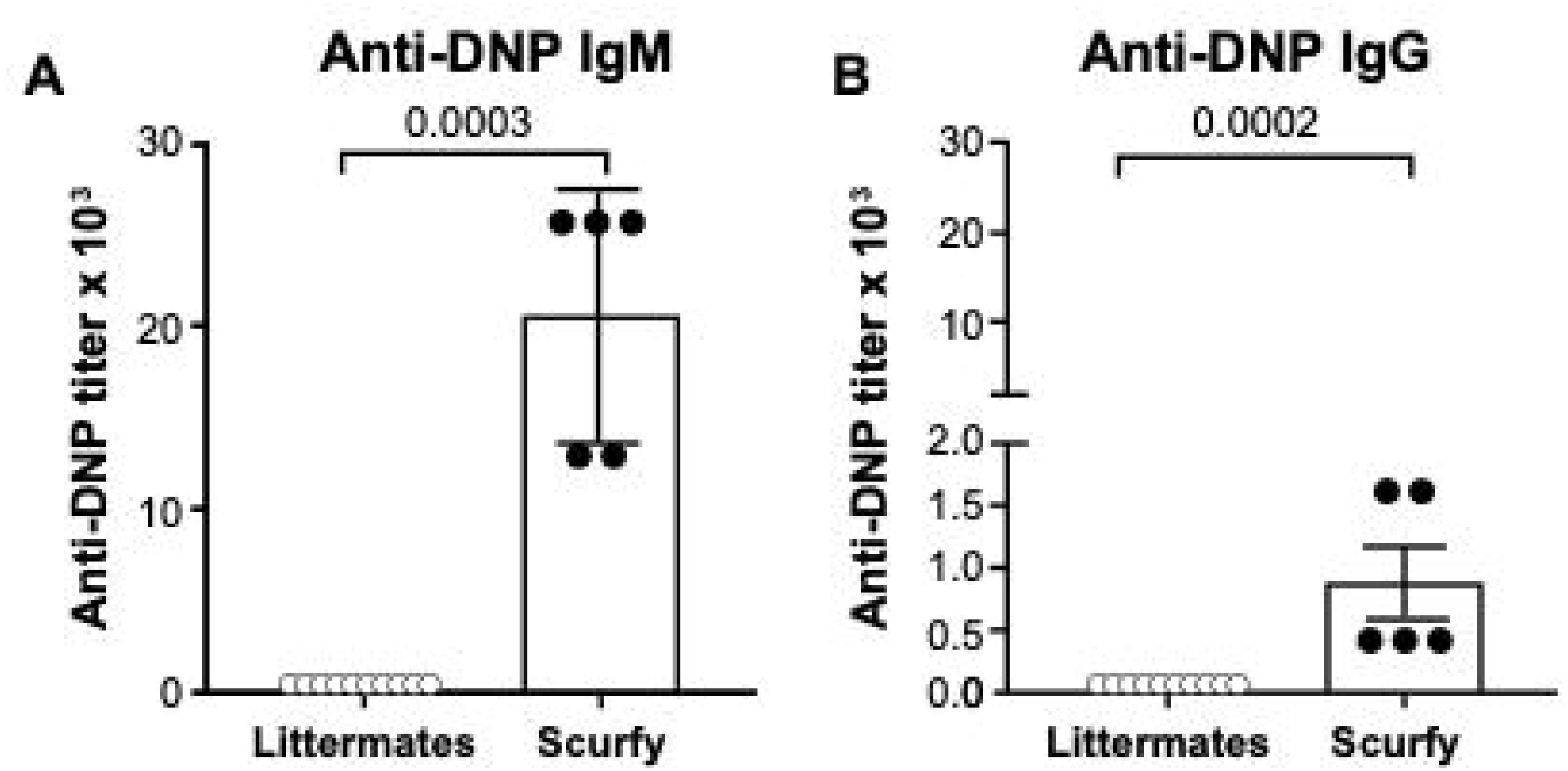
Mice were genotyped male F1 offspring from B6.*Foxp3^sf^*/^+^ females mated to B6 wild type males. Mice were 18 days old at the time of analysis. Fewer males carrying the scurfy gene survived until 18 days resulting in fewer mice in that arm of the analysis. **A.** IgM isotype polyreactive antibody was measured by reactivity with DNP as described and the assay was developed with anti-mouse IgM labeled antibody. **B.** IgG isotype polyreactive antibody was measured by reactivity with DNP as described and the assay was developed with anti-mouse IgG labeled antibody. Statistical analyses were done by two-tailed Mann-Whitney test and exact P values are shown. Error bars indicate standard deviations (n = 10 littermate controls (open circles), n=5 scurfy mice (filled circles)).

It was previously shown that infectious agents such as lactate dehydrogenase virus induced high titers of polyreactive antibodies in mice within 4 days of infection, suggesting that the induction was due to an innate immune response [5]. Indeed, it was found that viral induction of polyreactive antibodies was largely dependent on stimulation through toll-like receptors (TLRs), and mice with genetic inactivation of MyD88, an adapter protein necessary for the function of multiple TLRs had significantly reduced induction [9,28,29]. To examine whether MyD88 was also important in regulating homeostatic levels of natural antibodies, we examined mice with genetic inactivation of either Foxp3 (scurfy), MyD88 or both. It was expected that if MyD88 were necessary to maintain homeostatic levels of natural antibodies, then the MyD88 knockout mice would have reduced natural antibody titers. Furthermore, MyD88 genetic inactivation might also ameliorate the abnormally high levels of natural antibodies in scurfy mice. Plasma samples from genotyped 18-day old mice were tested for polyreactive (anti-DNP) antibody levels, and titers were determined for both IgM and IgG. The first two columns in figure 3A show the polyreactive IgM results from mice with wild type (wt) Foxp3 comparing wt MyD88 with MyD88 genetic inactivation. There was no statistically significant difference between the groups. Similar results were obtained for IgG subclass antibodies (Fig. 4B) indicating that MyD88 deficiency did not impact homeostatic levels of polyreactive antibodies in mice with normal Foxp3 expression. The last two columns of figure 3 panels show the results from scurfy mice carrying either a wt MyD88 gene or a MyD88 genetic inactivation. Although the scurfy mice again had high levels of polyreactive antibodies, there was no difference comparing MyD88 deficient and wt mice. Thus, while MyD88 is important in viral induction of polyreactive antibodies, its expression did not significantly affect homeostatic levels of polyreactive antibody titers in either Foxp3 wild type or scurfy mice.

**Figure 4.**
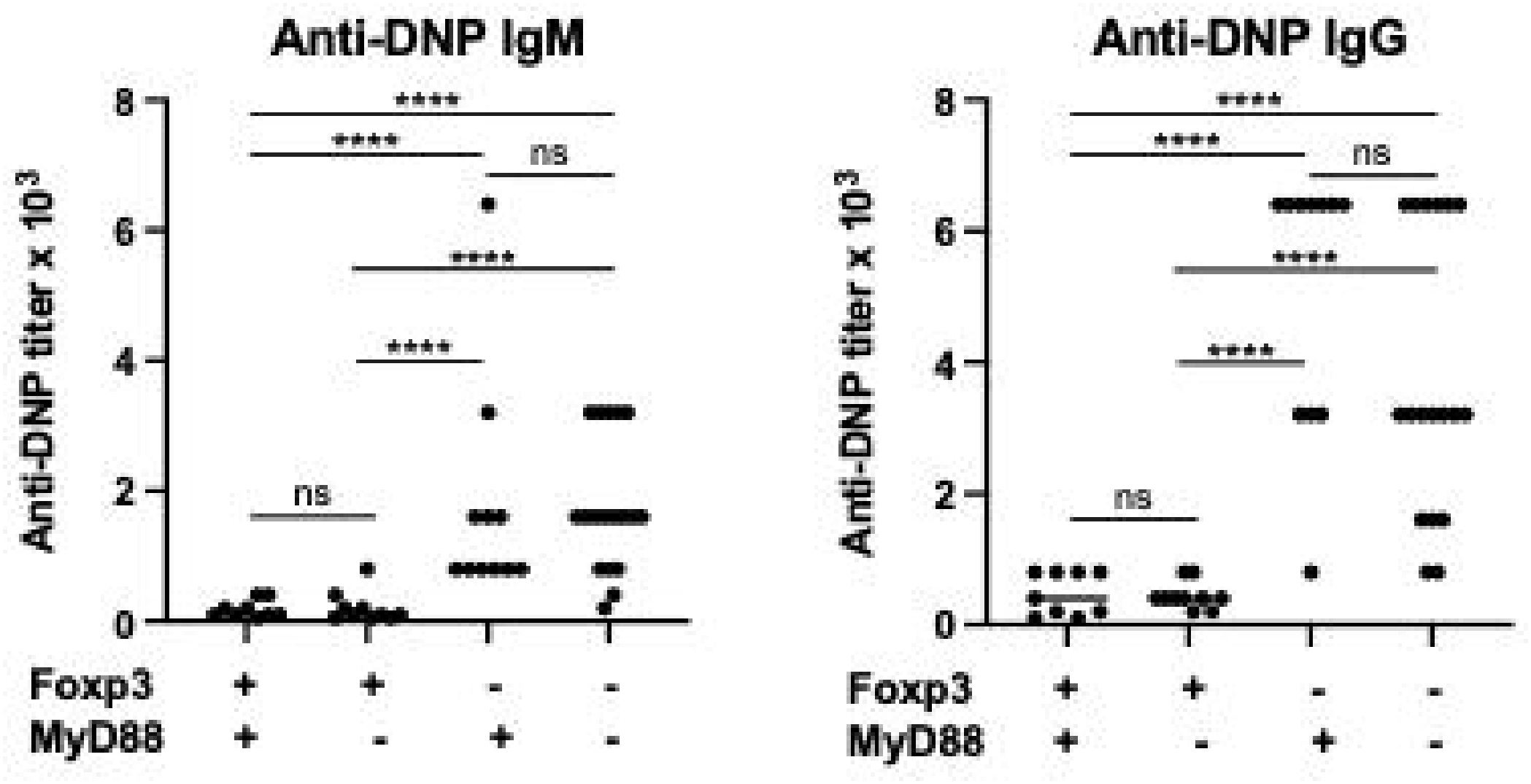
Each dot represents the mean reciprocal titer of anti-DNP reactivity of individual plasma samples analyzed in triplicate. Foxp3^+^ = Foxp3^+/Y^ and Foxp3^-^ = Foxp3^sf/Y^. MyD88^+^ = MyD88^+/-^ and MyD88^-^ = MyD88^-/-^. For (Foxp3^+/Y^ x MyD88^+/-^) n = 9; for (Foxp3 ^+/Y^ **/** MyD88 ^-/-^) n = 10; for (Foxp3^sf/Y^**/** MyD88^+/-^) n = 11; for (Foxp3^sf/Y^**/** MyD88^-/-^) n = 18. Statistical analyses were done by one-way ANOVA with a Tukey’s multiple comparisons post-test. ns = not significant and **** = p < 0.0001.

To determine if our findings in mice had relevance to humans, we analyzed serum samples from nine patients with clinical signs of IPEX syndrome or IPEX-like syndrome indicating Treg dysfunction. Mutations in Foxp3, which regulates Treg function, cause IPEX syndrome, and mutations in at least nine other genes cause IPEX-like syndromes [30]. Two of the patient samples, one with IPEX (Foxp3 Mutation c. 1010 G>A p. R337Q) and one with IPEX-like syndrome (no Foxp3 mutations, genetic defect unknown) had very high titers of polyreactive IgM (Fig. 5A) and IgG (Fig. 5B) compared to the 10 healthy controls. The findings of abnormally high polyreactive antibodies in two samples suggested that specific types of mutations might result in loss of Treg control over natural antibody levels, as was observed in the mouse studies.

**Figure 5.**
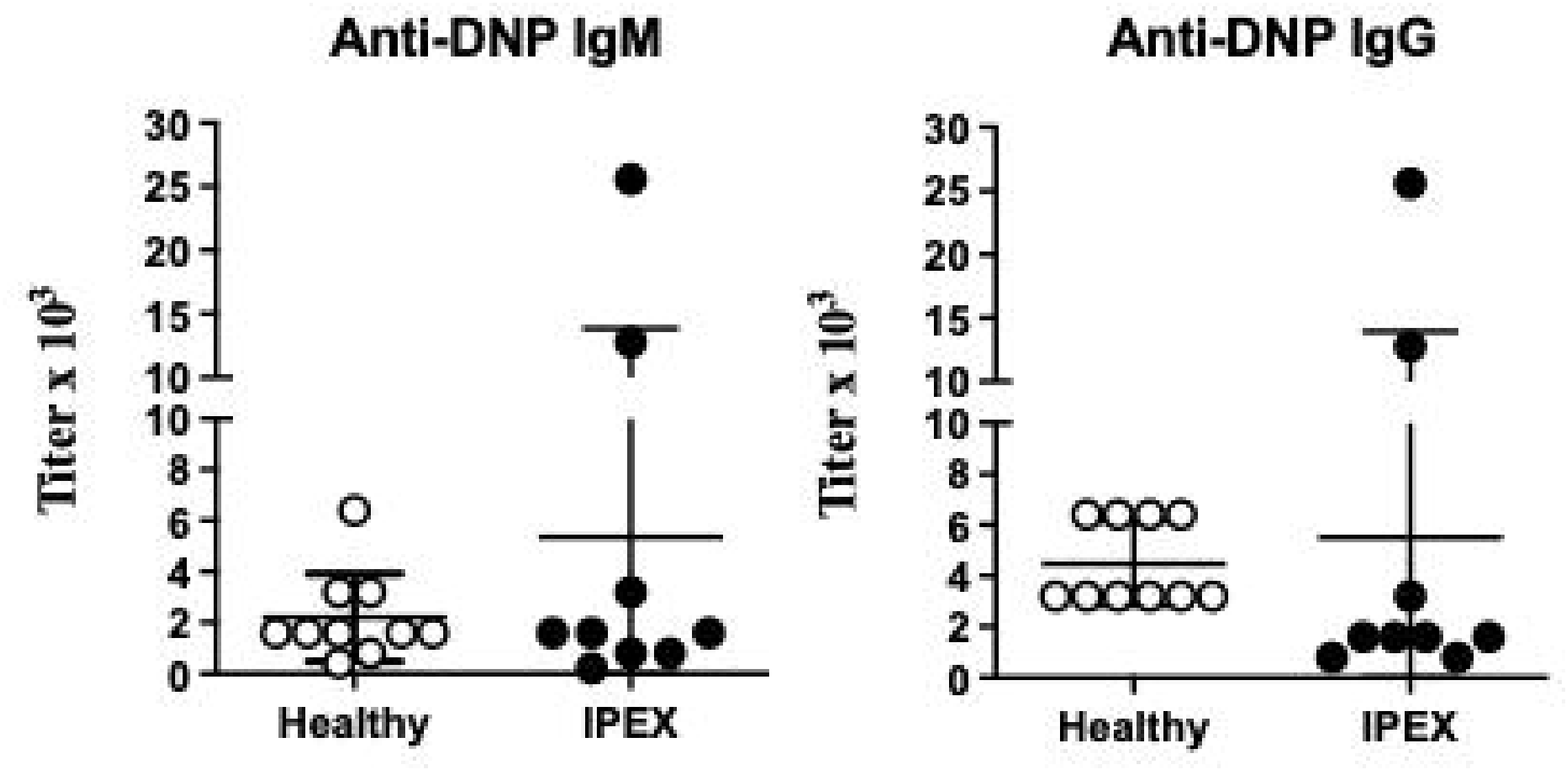
Serum samples from healthy individuals and patients with IPEX or IPEX-like syndrome were tested for polyreactivity by ELISA against DNP. Each point represents a single individual tested for anti-DNP IgM (A) or for anti-DNP IgG (B). The two highest data points for anti-DNP IgM from IPEX patients in (A) are from the same individuals who tested high for anti-DNP IgG (B). There was no statistically significant difference between the groups.

## Discussion

The current results indicate that Tregs exert potent regulatory activity over homeostatic levels of natural antibodies in mice, which include both polyreactive and autoreactive antibodies. Both IgM and IgG subclasses of natural antibodies, as measured by polyreactive antibody titers, increased significantly in mice either depleted of Tregs or deficient in Tregs due to mutations in Foxp3 (scurfy mice). In contrast to previous results showing that TLR signaling was important for pathogen-induced increases in natural antibody titers during infection[9], in uninfected mice we observed no significant effect on homeostatic levels of natural antibodies when TLR signaling was ameliorated by genetic inactivation of MyD88. This observation makes intuitive sense since little or no TLR signaling is expected in the absence of an infection.

In addition to higher polyreactive antibody titers, we also observed significantly higher levels of anti-dsDNA autoantibodies in Treg-depleted mice (Fig. 2E, F). Of course, regulation of autoantibodies is important in maintaining a healthy state and it is known that disease in scurfy mice is associated with increased levels of T cell-dependent IgG autoantibodies specific to skin antigens [31]. Disease in IPEX patients in also associated with autoantibodies against a wide spectrum of self-antigens, and one study found that 75% of IPEX patients had at least one defined autoantibody associated with disease [32]. It is known that Tregs play an important role in maintaining peripheral B cell tolerance [33–35], but this is the first study to show that regulatory activity extends to the natural antibody response, likely to prevent high titers of autoantibodies.

While all of the Treg-deficient or -depleted mice in our study had elevated levels of natural antibodies, only two of the nine Treg-defective patients we studied showed elevated levels of such antibodies. IPEX and IPEX-like syndrome patients have varying degrees of Treg dysfunction with heterogenous clinical manifestations so the level of Treg dysfunction may have been one factor influencing the differing results between mice and humans. There may also be additional control mechanisms over natural antibodies in genetically diverse humans that were not evident in the strain of genetically identical mice used in this study. That said, the finding of high natural antibody titers in two patients with Treg defects suggests that Tregs play an immunomodulatory role that should be further examined.

### Conclusion

In conclusion, our findings demonstrate that mice have higher polyreactive antibody titers in the absence of T regulatory cells. Although polyreactive antibodies have traditionally been considered to be dependent on pathogen-induced TLR signaling, our data suggests this is not always the case. These trends may also be observed in humans that have mutations in the *foxp3* gene thus Treg function (IPEX syndrome) or those that present with similar clinical outcomes (IPEX-like syndrome). These data support the role of Tregs in shaping the homeostatic natural repertoire in mice and some humans. Future studies will be required to elucidate the exact mechanism of natural antibody development and regulation throughout the mammalian lifespan.

## Funding Sources

This research was supported in part by the Intramural Research Program of the National Institutes of Health (NIH). The contributions of the NIH author(s) were made as part of their official duties as NIH federal employees, are in compliance with agency policy requirements, and are considered Works of the United States Government. However, the findings and conclusions presented in this paper are those of the authors and do not necessarily reflect the views of the NIH or the U.S. Department of Health and Human Services.

## Conflicts of Interest

The authors declare no conflicts of interest.

## Author Contributions

Conceptualization: KH, LM, LN

Data curation: MC, SG

Formal analysis: MC

Funding Acquisition: KH

Investigation: DM, UD, MC, SG, KH

Methodology: DM, UD, SG, KH

Resources: OMD, KH

Supervision: KH, LN

Visualization: SG, KH

Writing-original draft: DM, UD, MC, KH

Writing-review & editing: DM, MC, KH

## Data Availability Statement

The datasets generated during and/or analyzed during the current study are available from the corresponding author upon reasonable request.

## Notes

### Competing Interest Statement

The authors have declared no competing interest.

